# Does membrane tension help or hinder neck scission?

**DOI:** 10.64898/2026.12.08.772375

**Authors:** Adam Prada, Felix Frey, Anđela Šarić

**Affiliations:** Institute of Science and Technology Austria, 3400 Klosterneuburg, Austria; Department of Applied Physics and Science Education, Eindhoven University of Technology, 5600 MB Eindhoven, The Netherlands

## Abstract

Fundamental cellular processes, such as cell division and vesicle formation, rely on the constriction and scission of membrane necks. How membrane mechanics regulates these processes remains poorly understood. In particular, while membrane elasticity theory and *in vitro* experiments suggest that membrane tension promotes neck scission, experiments in living cells often indicate the opposite. Here we combine coarse-grained simulations and analytical theory to reconcile these observations. We consider two mechanisms by which a membrane neck is brought to scission: spontaneous constriction driven by membrane mechanics and active constriction driven by protein filaments. In both cases, we assume that scission occurs through the thermally activated opening of a membrane pore, with an energy barrier governed by membrane tension and neck radius. When the neck constricts spontaneously, increasing membrane tension reduces its radius and thereby facilitates scission. In contrast, when the neck is constricted by a filament, increasing tension promotes membrane detachment from the filament, allowing the neck to reopen and preventing scission. Both effects originate from a single mechanical principle: membrane tension favors a reduction in membrane surface area. During neck constriction, the tubular portion of the neck loses area, while the membrane connecting the neck to the rest of the cell gains area. The balance between these two geometric contributions determines whether tension drives constriction or opposes it, and ultimately whether tension promotes or hinders scission. Our findings establish a geometric framework for understanding the role of membrane tension in cellular membrane remodeling.

**Significance:** We resolve an apparent contradiction between membrane elasticity theory and experiments in living cells regarding the role of membrane tension in neck scission. Combining coarse-grained simulations and analytical theory, we show that membrane tension can either promote scission by driving spontaneous neck constriction or hinder it by causing the membrane to detach from constricting protein filaments. Constricting a neck reduces the area of its tube but enlarges the membrane that connects it to the rest of the cell. Because tension always acts to reduce membrane area, it assists constriction and promotes scission when the tube loses more area than the connecting membrane gains, and opposes constriction and hinders scission otherwise. One geometric rule thus accounts for both outcomes.

## Introduction

Cells and their membranes are constantly reshaped during biological processes such as cell division, vesicle budding and endocytosis (1). Although these processes involve different molecular machineries, from a physical point of view, they share a common mechanism: the formation, constriction, and scission of a membrane neck under the effect of membrane tension (Fig. 1a).

**Figure 1:**
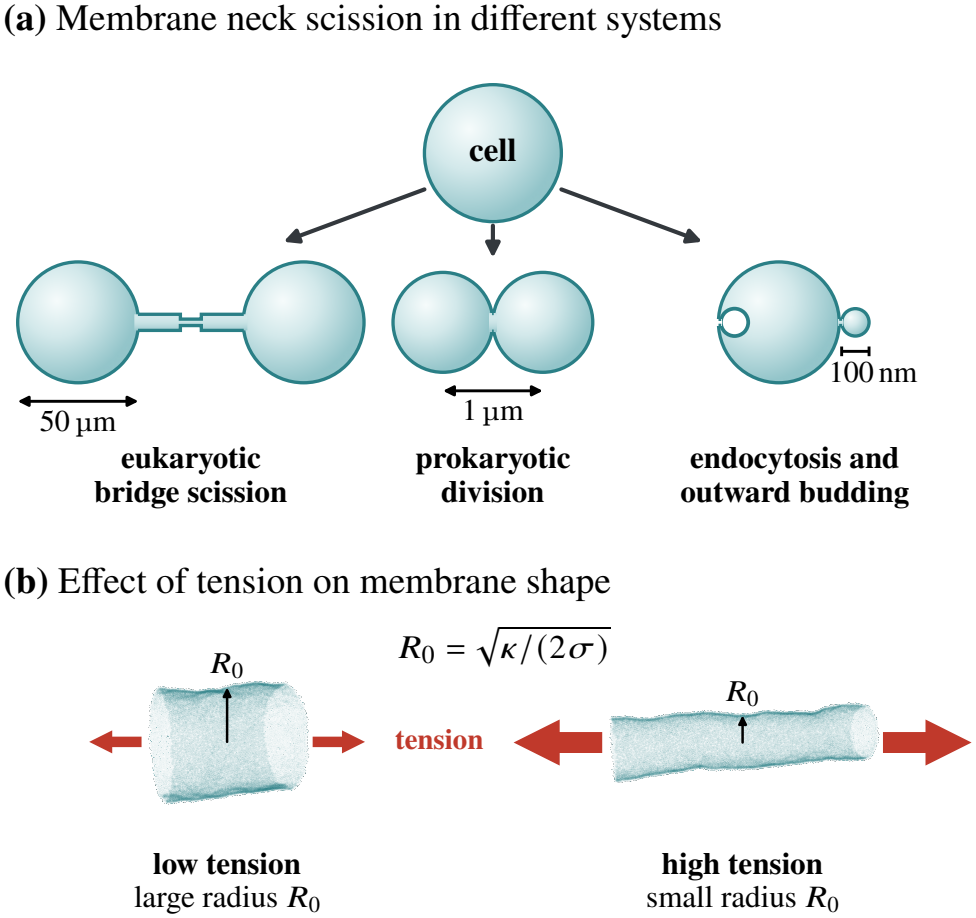
Membrane neck scission in different systems and the effect of membrane tension. **(a)** Membrane neck scission in different biological systems, with the corresponding membrane shapes and typical sizes. Endocytosis and outward budding are shown on the same cell, as an inward and an outward bud. **(b)** The radius of free membrane tubes, 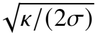, is determined by a balance of membrane tension and bending rigidity. Low tension gives a large radius and high tension gives a small radius.

The constriction and scission of membrane necks are governed by the interplay between the forces driving membrane deformation and the mechanical response of the membrane, which depends on its material properties and physical state. Two physical parameters are particularly important: bending rigidity and membrane tension. Bending rigidity κ describes how resistant the membrane is to bending deformations and is determined by its lipid composition. Membrane tension *σ* reflects the availability of lipids, and therefore the adaptability of the membrane under deformations (2–4). In contrast to the bending rigidity, which is a material parameter, membrane tension is a system variable that can vary with the membrane’s state or geometry. While the influence of bending rigidity on membrane constriction is well established both in theory and in experiments — larger κ leads to a larger energetic cost of membrane deformations — the effect of membrane tension is far less straightforward.

The naive expectation, rooted in continuum mechanics, is that increasing membrane tension promotes the constriction and scission of membrane necks, in line with the Rayleigh–Plateau-type pearling instability of membrane tubes (5–7). Indeed, membrane elasticity theory predicts the equilibrium radius of a free membrane tube (or neck) to be 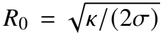 (8), implying that higher tension yields a smaller neck radius (Fig. 1b). This result suggests that a tube under higher tension, being narrower, could be cut more easily by thermal fluctuations. In line with tension-driven constriction, *in vitro* experiments showed that increasing membrane tension can constrict membrane tubes into a series of pearls (9).

Surprisingly, experiments in living cells often indicate the opposite: elevated membrane tension can delay or inhibit membrane scission. For example, in eukaryotic cells, the time required to sever intercellular bridges increases with membrane tension, as inferred from retraction dynamics (10). Similarly, reducing membrane tension in endosomes leads to an increased number of intralumenal vesicles (ILVs), which are generated by inward budding and scission of the membrane (11). Additionally, membrane-associated structures like caveolae, which act as tension buffers (12–14), have been shown to facilitate abscission during cytokinesis (15) and elevated membrane tension has been reported to result in stalled vesicle intake during clathrin-mediated endocytosis (16).

This apparent contradiction between physical theory and cell experiments has fueled a long-standing debate over how membrane tension regulates neck scission (10, 17–19). In cells, however, a membrane neck is not an isolated tube. It is connected at both ends to the rest of the cell: the part of the cell whose shape is held fixed by the cytoskeleton or by the cytoplasmic contents.

In this work, we address this debate by analyzing the role of membrane tension separately for the different ways in which a neck can be brought to scission. To be cut, a neck must first become narrow, because the energy barrier for scission grows with the square of the neck radius (shown below). A neck can become narrow in two basic ways: either (1) it constricts spontaneously, because a narrower neck has a lower energy, or (2) it is constricted actively by protein filaments from the inside, such as ESCRT-III (endosomal sorting complex required for transport III) (10, 11, 20, 21), against the resistance of the membrane. We call these two mechanisms spontaneous constriction and filament-driven constriction.

Once the neck is narrow, we assume that it is cut in the same way in both cases: a pore opens in the neck through thermal fluctuations, and membrane must be pulled in to close the two open ends. This assumption follows the common view that fission proteins do not cut the membrane themselves but constrict it, so that the final change of topology is a thermally activated rearrangement of the lipid bilayer (22, 23). ESCRT-III filaments, for example, have been found to leave or disassemble before the neck breaks (24, 25), and in coarse-grained simulations the neck breaks spontaneously as the filament disassembles (26), with pores opening where the membrane curvature is highest (27).

Here, we first introduce a minimal analytical model of a membrane neck that is connected at both ends to the rest of the cell. We also introduce a model of the scission step, which is the same for both mechanisms. We then analyze (1) spontaneous constriction and find that membrane tension promotes scission, because the constricted neck becomes narrower and the scission barrier decreases. Next, we study (2) filament-driven constriction using coarse-grained molecular dynamics simulations and analytical theory. Similarly to what has been found in living cells, we find that the probability of scission decreases monotonically with membrane tension. In our simulations, scission fails because the membrane detaches from the filament. Our analytical model of filament-driven constriction confirms that tension hinders scission by favoring detachment over scission. Finally, we show that the results for both mechanisms follow from how constriction changes the surface area of the neck, and that the geometry of the neck determines which of the two mechanisms applies. Our results provide a simple, testable framework for interpreting experiments.

## Methods

### Model of a membrane neck and its scission

To study the role of membrane tension analytically, we consider membrane elasticity theory. With the intention of creating a minimal model, we treat the neck as a cylinder of variable radius *r*_N_ and length *L*_N_ (the neck tube), flanked by two cylinders (one on each side) of radius *R*_C_ representing the rest of the cell (Fig. 2a). While this cylindrical geometry only crudely approximates the shape of membrane necks in experiments or simulations, it captures the competition between the neck tube and its connection to the rest of the cell, which we describe below.

**Figure 2:**
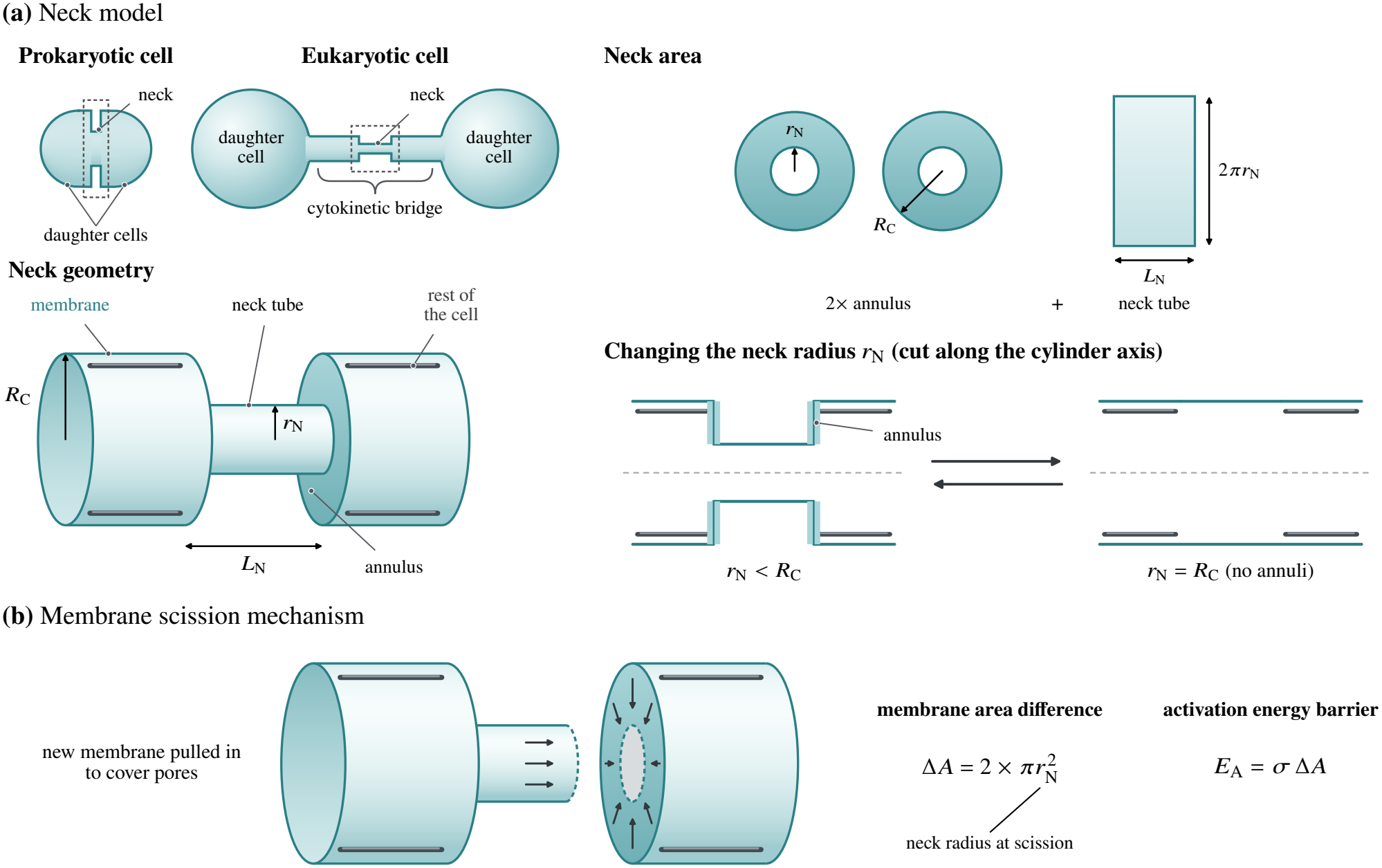
Model of a membrane neck and of its scission. **(a)** Top left: a dividing prokaryotic cell and a dividing eukaryotic cell, each with its neck in the dashed box. Below them: a membrane neck is modeled as a cylinder of variable radius *r*_N_ (the neck tube), flanked on each side by a cylinder of fixed radius *R*_C_, which represents the rest of the cell. The annuli (shaded) are the flat rings connecting the neck tube to the cylinders of radius *R*_C_; as the cut along the cylinder axis (bottom right) shows, they vanish when *r*_N_ = *R*_C_. A neck is created by the removal of cytoplasmic contents from a region of length *L*_N_. The area of the neck is that of the neck tube plus the two annuli (top right). **(b)** Scheme of the membrane scission model, which applies to a neck of any radius *r*_N_. A pore opens in the membrane at the point of highest curvature, and membrane needs to be pulled in to cover the two resulting openings, at an energy cost set by the membrane tension.

In this model, the neck radius *r*_N_ is the only free variable and adjusts to minimize the membrane shape energy, whereas the neck length *L*_N_ and the cell radius *R*_C_ are controlled externally and treated as constants to represent a specific biological context. In some biological situations, these two lengths change as division proceeds; we return to this point in the Discussion. The bending rigidity κ is a material constant of the membrane, and the membrane tension *σ* is a system parameter, which we vary between calculations but keep constant within each of them. Table 1 lists the values of all parameters of the analytical model and the measurements they are based on.

**Table 1:**
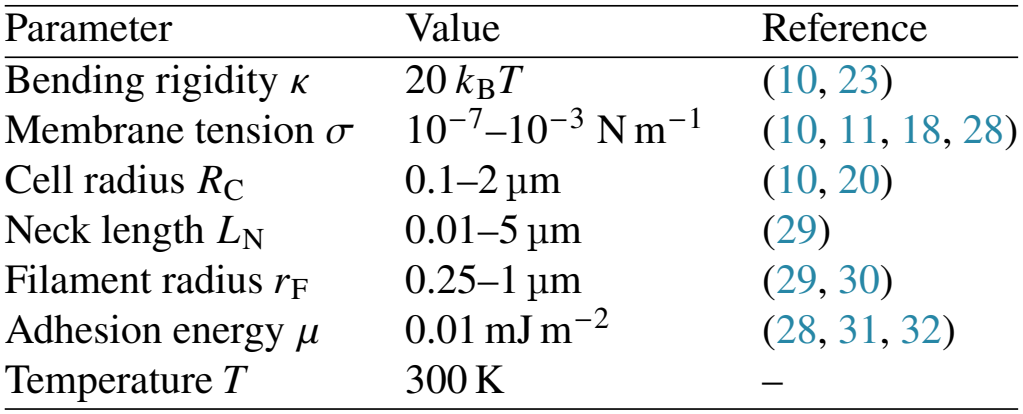
Parameters of the analytical model. We use values plausible for membrane necks in cells and scan the parameter space to map the regimes. The references contain experimental values we used as inspiration.

Our model is intended to be as general as possible and does not include the way the neck is created. We envisage that multiple biological processes can lead to neck creation *in vivo* (33). In the case of cell division, we expect the cell to remove the cytoskeleton and other obstructions from the neck region (34). This would leave the membrane in the neck region free to change its radius, while the rest of the cell keeps its shape. For example, the intercellular bridge of dividing animal cells is originally filled with bundles of microtubules (35). These are severed where the membrane is to be cut, before the membrane itself is cut (36, 37), which creates a membrane neck that can change its radius.

In the geometry of our model, the neck tube is connected to each of the two cylinders that represent the rest of the cell by a flat membrane annulus of inner radius *r*_N_ and outer radius *R*_C_. The area of the neck (including the annuli) is then given by (Fig. 2a):

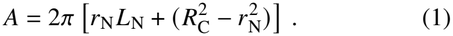

Constricting the neck changes this area in two opposite ways: the tube becomes thinner and loses area, whereas the two annuli grow, because the hole they surround becomes smaller. Which of the two effects dominates depends on the length of the neck relative to its width, as we discuss in the last section of the Results.

To express the shape energy of the membrane, we use the Helfrich Hamiltonian (38)

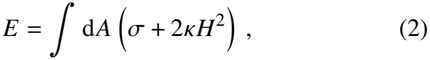

where the integral runs over the surface of the membrane, *σ* is the membrane tension, κ is the bending rigidity, and *H* is the mean curvature. The Gaussian curvature term is omitted from Eq. 2, because by the Gauss–Bonnet theorem it only contributes a constant as long as the topology of the membrane does not change (3). In our model geometry (Eq. 1), the annuli are flat, so only the neck tube contributes to the bending energy. The shape energy of the neck is then

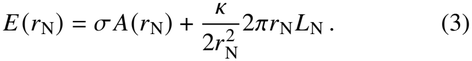

To simplify the expressions, we express the energy in units of κ as

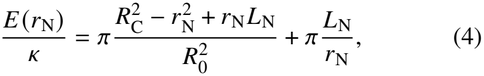

where 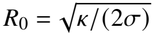 is the radius of a free tube, set by the balance of bending rigidity and membrane tension. Depending on the neck length, the cell radius and the membrane tension, this neck energy can decrease or increase upon constriction, which determines whether the neck can constrict spontaneously. This energy underlies both mechanisms analyzed below, and we discuss its general properties in the last section of the Results. Whichever way the neck has been constricted, successful division requires the scission of the membrane neck. We assume that scission happens through the opening of a pore in the membrane (Fig. 2b), which is a rare, thermally activated event. To analyze this process, we use Kramers’ rate theory. It can be shown (39) that in the overdamped regime with activation energy barriers much higher than the thermal energy, we can obtain an equation for the escape rate reminiscent of the simpler Arrhenius–Eyring rate (40)

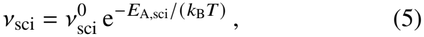

where *k*_B_ is the Boltzmann constant, *T* the temperature, 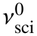 is a temperature-independent scission prefactor and *E*_A,sci_ is the activation free energy barrier of the event, i.e., the energy that needs to be put in at the initial state to reach the transition state before the system spontaneously relaxes to the final state.

In our model, neck scission changes the topology from one cylinder to two capped cylinders. For this, extra membrane area has to be pulled in to cover the two openings, as illustrated in Fig. 2b. We take the state in which the two openings have just been covered as the transition state. Using the interpretation of membrane tension as the energy required to pull a unit of membrane area out of a reservoir, we can then express the activation energy for scission as

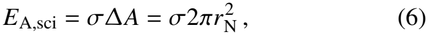

where the excess membrane area 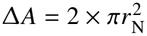 is given by two circular disks of radius *r*_N_. In principle, one also needs to add the contribution of the Gaussian curvature to Eq. 6, but this only adds a constant that is independent of membrane tension and of the neck radius. It does not change how the barrier depends on tension, so we omit it in what follows; like the rate prefactors, it would shift the competition between scission and detachment by a factor that does not depend on tension.

Equation 6 applies to any neck of radius *r*_N_, regardless of how the neck has been constricted, and we use it for both mechanisms below. It shows that the scission barrier grows with the square of the neck radius, so that a neck must be narrow to be cut, and that at a fixed neck radius, the barrier increases with membrane tension. Tension can therefore promote scission only if it also makes the neck narrower.

### Computational details

The simulations were carried out using the LAMMPS software (41) with the built-in Yuan–Li–Zhang (YLZ) membrane model (42) and the previously developed ESCRT-III filament model (20, 21, 25, 26). A membrane tube of YLZ particles, periodic along its axis, was constricted from the inside by a helical filament of rigid triplet subunits that adhered to the membrane. Membrane tension was set with a barostat, as introduced previously (43). We followed the protocol of randomized constriction and slow disassembly, which was previously shown to lead to the most reliable scission (26): the filament was constricted to a small radius of curvature and then disassembled from its ends. The success of scission was determined by visual inspection using the OVITO software (44), which was also used to render the simulation snapshots. The parameters, the relation between the barostat pressure and the membrane tension, and the details of the protocol are given in Appendix A.

## Results

### Spontaneous constriction: tension promotes scission

We first consider a neck that constricts spontaneously, i.e., a neck whose energy decreases upon constriction (Fig. 3a). This is the case, for example, for a neck of length *L*_N_ = 2 µm at *σ* = 1 ×10^−4^ N m^−1^: its energy decreases from the cell radius all the way down to a minimum just above the free-tube radius *R*_0_ (*r*_N_ ≈1.01 *R*_0_, Fig. 3b). Once the cell has removed the cytoplasmic contents from the neck region, such a neck therefore constricts without any active force. Since the constricted geometry is the energy minimum, the neck can remain in this geometry for extended periods of time. Successful division then requires the scission of the membrane neck.

**Figure 3:**
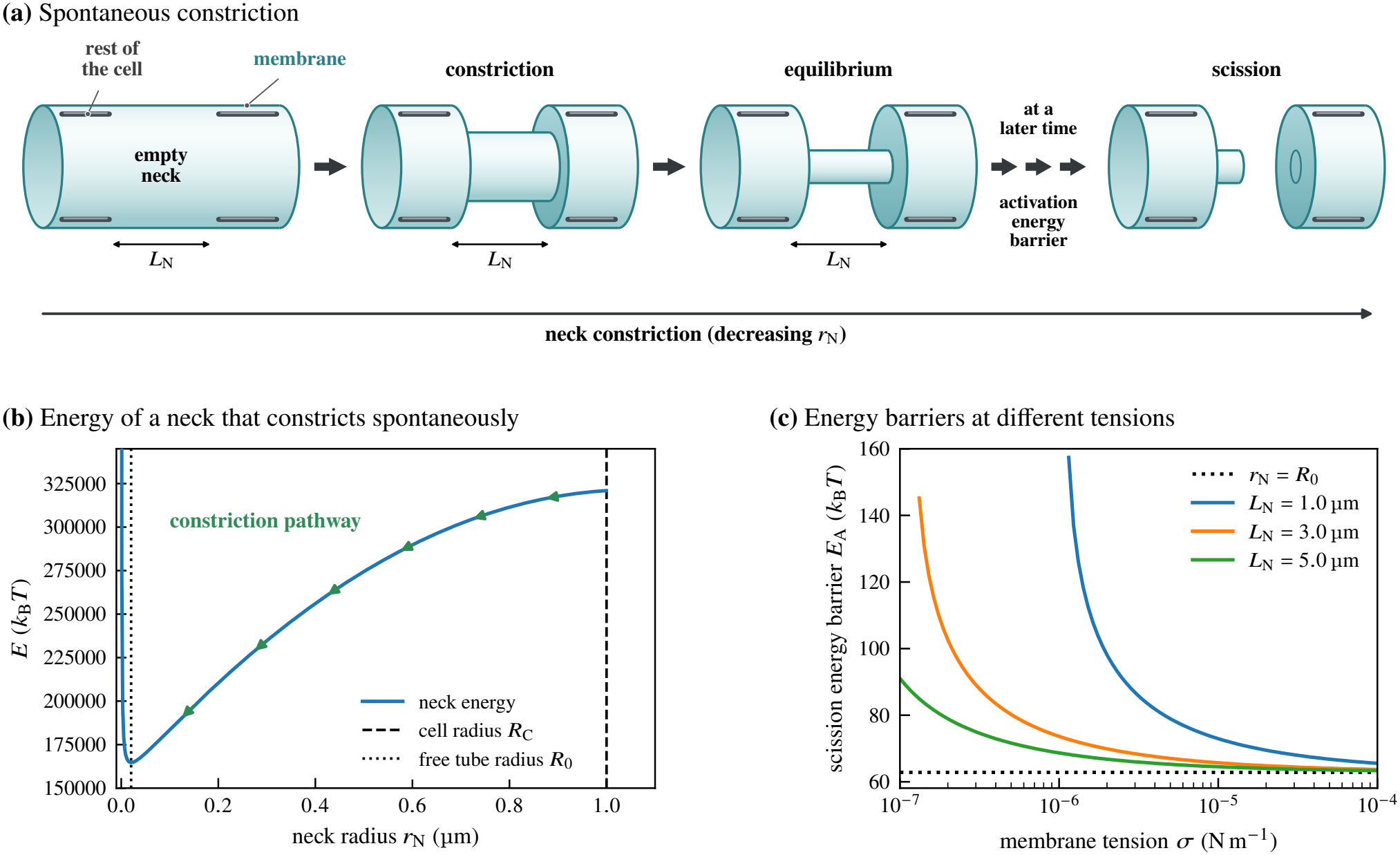
Spontaneous constriction. **(a)** Scheme of scission by spontaneous constriction. Before constriction, the cell has to remove cytoplasmic contents from the volume of the neck, a region of length *L*_N_. After that, the neck is free to constrict to its equilibrium geometry, where it undergoes scission once the activation barrier is overcome. **(b)** Energy of a neck that constricts spontaneously as a function of the neck radius (Eq. 4), for *L*_N_ = 2 µm, *σ* = 1 × 10^−4^ N m^−1^, κ = 20 *k*_B_*T* and *R*_C_ = 1 µm. The energy decreases upon constriction down to a minimum close to the free-tube radius *R*_0_. **(c)** The activation energy barrier for neck scission (Eq. 6) at the constricted energy minimum for different membrane tensions and neck lengths *L*_N_. For longer necks and higher tensions, the activation energy approaches the expected value for a free membrane tube (black dotted line) being cut in the way described in Fig. 2b. The curves end at low tensions, where the neck has no constricted energy minimum.

To obtain the scission barrier, we evaluate Eq. 6 at the radius of the constricted energy minimum. When we plot this activation energy for necks of different lengths at different tensions (Fig. 3c), we clearly see that *E*_A,sci_ decreases with tension, i.e., *when the neck constricts spontaneously, tension promotes scission*. Higher tension makes the constricted neck narrower, and this more than compensates for the higher cost of pulling in membrane at higher tension. In addition, we see that our model satisfies the correct limit at high tensions and large neck lengths, both of which are equivalent to having a free membrane tube of radius *R*_0_, for which 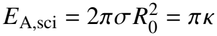 (black dotted line). At low tensions, the curves in Fig. 3c end, because the neck no longer has a constricted energy minimum and does not constrict spontaneously; we discuss this condition in the last section of the Results.

### Filament-driven constriction: tension hinders scission

Many necks in cells do not constrict spontaneously. If the energy of a neck increases upon constriction, the neck rests at the cell radius, *r*_N_ = *R*_C_, where the scission barrier (Eq. 6) is so high that the scission rate is negligible. Such a neck must be constricted actively, and in many biological systems, this is done by protein filaments such as ESCRT-III that assemble inside the neck. We first study this mechanism with coarse-grained molecular dynamics simulations and then develop an analytical model based on the simulation results.

#### Simulations of filament-driven constriction

To study filament-driven constriction, we make use of coarse-grained molecular dynamics simulations based on a model for cargo budding driven by ESCRT-III filaments (21). The same model was later also used to elucidate the division of archaeal cells of *Sulfolobus acidocaldarius* (20, 25, 26). A cylindrical membrane tube, modeled as a one-bead-thick membrane (42), is constricted from the inside by an elastic helical filament that adheres to the membrane (Fig. 4a). After equilibration, the filament constricts the tube by changing its radius of curvature and then disassembles, which leads to either scission or failure (Fig. 4b). Membrane tension is controlled with a barostat (43). The model and the simulation protocol are summarized in the Methods and given in full in Appendix A.

**Figure 4:**
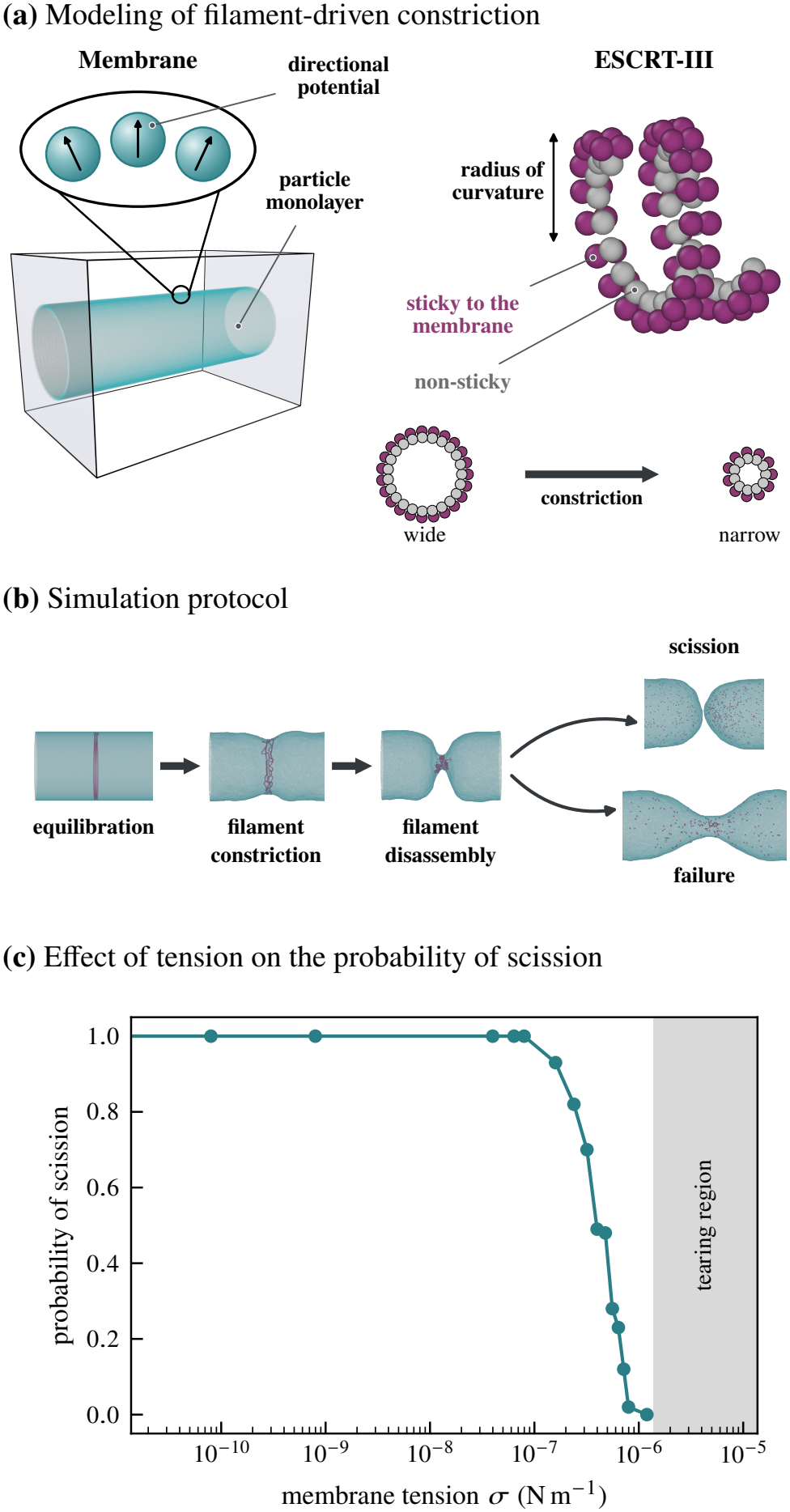
Computational model of a membrane neck constricted by a filament from the inside. **(a)** The membrane was modeled as a single layer of particles interacting via the directional two-body YLZ potential (left). The filament (ESCRT-III) was modeled as a helical polymer of triplets of beads connected with harmonic springs. External beads adhere to the membrane (right). The filament constricts the neck by decreasing the radius of curvature of its helix (bottom right: a wide and a narrow ring, seen along the neck axis). **(b)** The simulation proceeds by constriction caused by a change in the radius of curvature of the filament helix, followed by a disassembly of the filament into monomers. In case of failure, the membrane detaches from the disassembling filament before the neck is cut. **(c)** A graph of the probability of scission as a function of tension. At high tensions, the membrane of the computational model tears in an uncontrolled way (shaded region). This behavior is similar to biological membranes although the numerical value of the rupture tension in experiments is around two orders of magnitude larger.

Following this protocol, we find that the probability of scission goes to zero with increasing membrane tension (Fig. 4c, teal line). This is followed by uncontrolled “scission” at high membrane tension, which is characterized by violent membrane tearing (Fig. 4c, shaded region). The decrease of the scission probability with tension is in line with *in vivo* experiments showing that increased membrane tension hinders controlled division in ESCRT-III-driven systems (10). Importantly, the simulations show how scission fails: as the filament disassembles, the membrane detaches from it and the neck expands back instead of being cut (Fig. 4b). Filament-driven constriction therefore does not guarantee scission, because the membrane can detach from the filament. We hypothesize that the same scenario also applies when the scission of a neck constricted by a filament fails *in vivo*. This key observation motivates the detachment pathway of our analytical model, in which scission competes with detachment of the membrane from the filament.

#### Analytical model of filament detachment

In the analytical model, we consider a neck of length *L*_N_ = 0.1 µm and a cell radius *R*_C_ = 1 µm (Fig. 5). Without a filament, this neck rests at *r*_N_ = *R*_C_, which is its energy minimum at all tensions considered here. In the computational model of neck constriction (Fig. 4), an elastic adhesive filament inside the membrane tube narrows the tube. In the simulations, this process was divided into constriction and disassembly, which we merge in the analytical model. As a consequence, we assume a filament-adhered membrane neck that decreases in size with the filament. As the adhesive filament shrinks, the simulations show two possible outcomes: membrane scission, or detachment from the filament followed by expansion of the neck. The competition between these two outcomes decides whether filament-driven constriction ends in scission. As we show below, membrane tension hinders the scission of a neck constricted by a filament because it makes detachment faster relative to scission.

**Figure 5:**
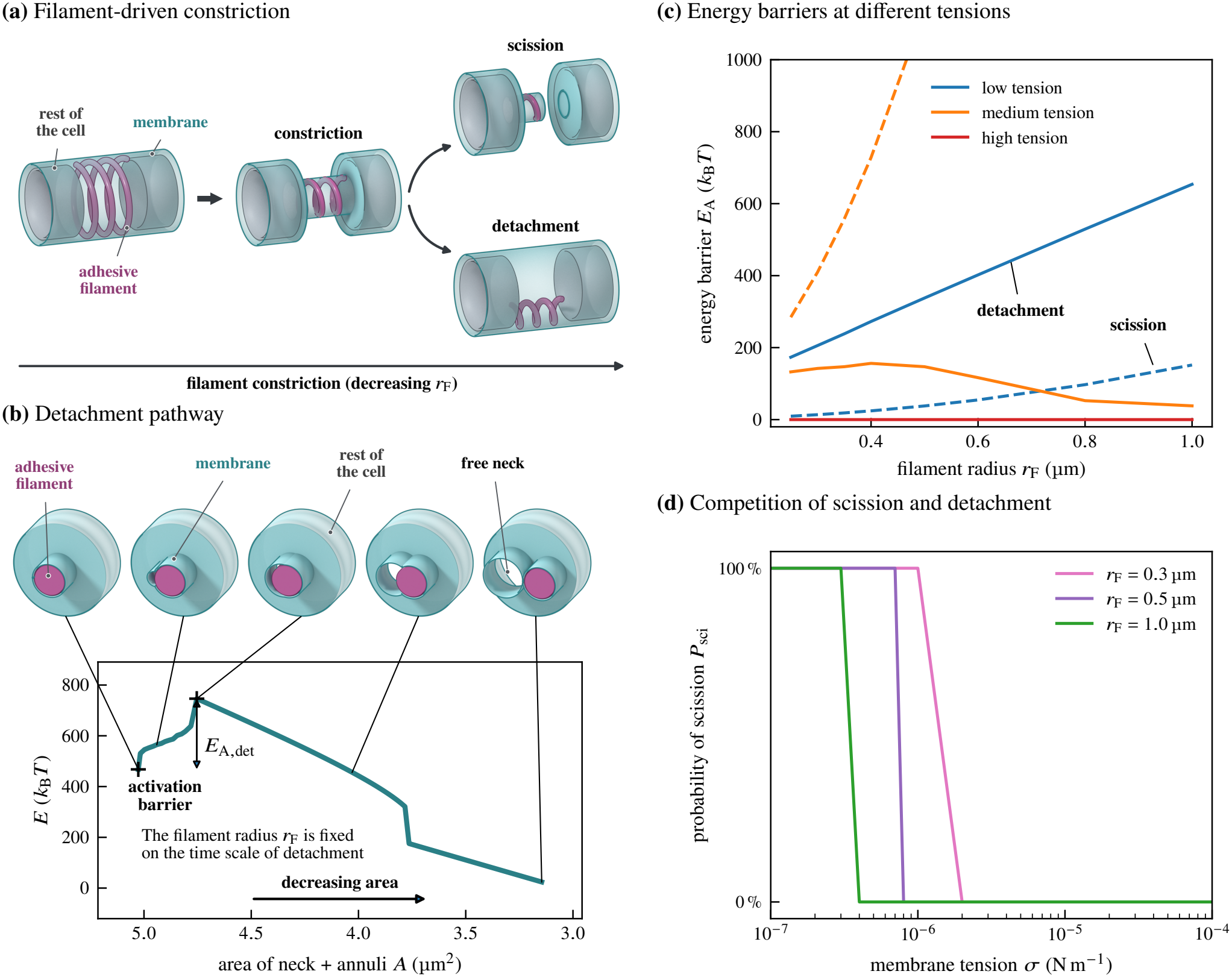
Filament-driven constriction. **(a)** Scheme of filament-driven constriction. At the beginning, the neck is occupied by an adhesive filament of radius *r*_F_, which decreases its radius until either scission or detachment of the membrane from the filament occurs. **(b)** An example of an energy landscape of the detachment pathway for *σ* = 10^−6^ N m^−1^ and *r*_F_ = 0.5 µm. The drawings show the cross-section of the tube at five points of the pathway, with the annulus at its far end and the rest of the cell behind it. **(c)** The activation barriers for detachment (solid lines) and scission (dashed lines) at different filament radii, at low, medium and high tension (*σ* = 10^−7^, 3 × 10^−6^ and 10^−4^ N m^−1^). At high tension, there is no barrier to detachment, and the scission barriers are too high to be seen in the graph. **(d)** The effect of tension on the competition between scission and detachment. At every computed tension, the probability is practically 0 or 1; the sloped segments only connect neighboring computed tensions. The vertical axis is the probability of scission, *P*_sci_, given that either scission or detachment occurs (*P*_sci_ + *P*_det_ = 1, Eq. 8): 100 % means that the neck is always cut, 0 % that the membrane always detaches first. The ratio of probabilities for scission and detachment is shifted toward detachment with increasing membrane tension and filament radius. All graphs are shown for κ = 20 *k*_B_*T*, *R*_C_ = 1 µm, *L*_N_ = 0.1 µm and *μ* = 0.01 mJ m^−2^.

Next, we build a simple model of this competition between scission and detachment that does not depend on the details of the simulations. We picture the filament as an adhesive cylinder of radius *r*_F_ that lines the inside of the neck (Fig. 5a). Over time, this cylinder shrinks from the cell radius *R*_C_ down to zero and pulls the membrane inward with it. The constriction of the filament is driven actively; in our model, we do not consider the energy that drives it. As long as the membrane stays attached, the neck narrows together with the filament and can eventually be cut. In contrast, if the membrane detaches from the filament before that happens, nothing holds the neck anymore, and it widens again.

We assume that scission works as for a free neck (Eq. 6), with the filament radius *r*_F_ as the neck radius. We further assume that the membrane is bound to the filament at many adhesion contacts, as in ESCRT-III filaments, in which the membrane-binding regions of all subunits form a continuous membrane-binding surface (45, 46). The membrane therefore does not detach everywhere at once, but locally attaches and detaches due to thermal fluctuations, similar to cell adhesion contacts (47, 48), and the neck expands only once the membrane has detached from a sufficiently large part of the filament. The degree of wrapping of the filament during this process is unknown, so we treat it as a free variable: at each stage of detachment, it takes the value that minimizes the energy of the neck. The geometry we assume for the neck during detachment is described in Appendix B (Fig. 7). The energy of the neck during filament detachment at fixed filament radius *r*_F_ combines the tension energy of its area, the adhesion energy of the membrane wrapped around the filament, and the bending energy of the tube:

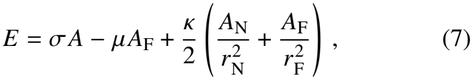

where *A* is the membrane area of the tube + annuli, *A*_F_ and *A*_N_ are the areas of the wrapped and the free part of the tube, and *μ* is the adhesion energy per area. The areas are given in terms of the geometry in Appendix C. Finally, we assume that detachment follows the path of lowest energy along which the membrane area of the tube + annuli decreases. We use this area to measure the progress of detachment because the neck has its largest area when the membrane is fully wrapped around the filament: as the membrane detaches and the neck widens, area is released and pulled into the rest of the cell by tension.

Along this path, the energy rises to a maximum before the neck expands (Fig. 5b), which gives the energy barrier for detachment *E*_A,det_. We compare it with the barrier for scission at the same filament radius (Fig. 5c). The barrier for detachment always decreases with tension, in line with the intuition of tension “pulling the membrane away” from the neck region; at high tension, there is no barrier at all, and the neck expands immediately. The barrier for scission, in contrast, increases with both tension and filament radius. At low tension, scission barriers are much lower than detachment barriers at all filament radii, whereas at medium and high tensions, detachment barriers are lower.

To compare these barriers with the simulations, we convert them into probabilities (Appendix C). Because the filament shrinks slowly, whereas scission and detachment are rare but almost instantaneous events, the probabilities of scission and detachment at a given filament radius are in the ratio of their rates,

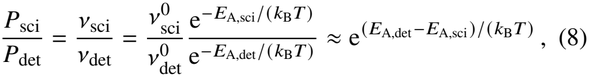

where we assume equal prefactors, 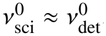. Fig. 5d shows this ratio for different tensions and filament radii. We find that at high tensions, detachment is far more likely than scission. Scission is likely only at low to moderate tensions, and the higher the tension, the smaller the filament radius *r*_F_ must be for scission to become more likely than detachment. This is how membrane tension hinders the scission of a neck constricted by a filament: it lowers the energy barrier for detachment and raises the barrier for scission, and thereby shifts the competition toward detachment.

The predicted rates vary over tens of orders of magnitude with both filament radius and tension. At large filament radii, neither event happens even on macroscopic time scales, and the filament slowly constricts the neck; only at smaller radii does scission or detachment occur. Scission is therefore possible only if the membrane does not detach before the filament reaches small radii (Appendix C).

Fig. 5d gives probabilities at a fixed filament radius, whereas in the simulations (Fig. 4c) the filament radius changes with time, so the two cannot be compared directly. Nevertheless, they show the same trend: the transition from scission to detachment occurs in a similar range of tensions, which makes the model plausible.

### Neck geometry determines the required mechanism for neck constriction and the effect of tension

So far, we have analyzed the two mechanisms separately and found that membrane tension acts on them in opposite ways. We now ask what determines whether a neck constricts spontaneously or must be constricted by a filament, and why tension acts in opposite ways in the two cases. Both answers lie in how constriction changes the area of the neck, which dominates the change in its energy (Eq. 4) except at radii close to *R*_0_.

Constricting the neck changes its area in two opposite ways (Eq. 1): the tube becomes thinner and loses area, whereas the two annuli grow. Which of the two wins depends on the length of the neck relative to its width, not on its absolute length: constriction reduces the total area as long as the neck is longer than its diameter, *L*_N_ > 2*r*_N_, and increases it otherwise. This is the sense in which we call a neck long or short. In a long neck (*L*_N_ > 2*R*_C_), the tube makes up most of the area, so constriction reduces the total area from the start. In a short neck (*L*_N_ ≪ 2*R*_C_), the annuli make up most of the area, so constriction increases the total area, and the area is smallest when the neck is fully expanded to the cell radius (Fig. 6a).

**Figure 6:**
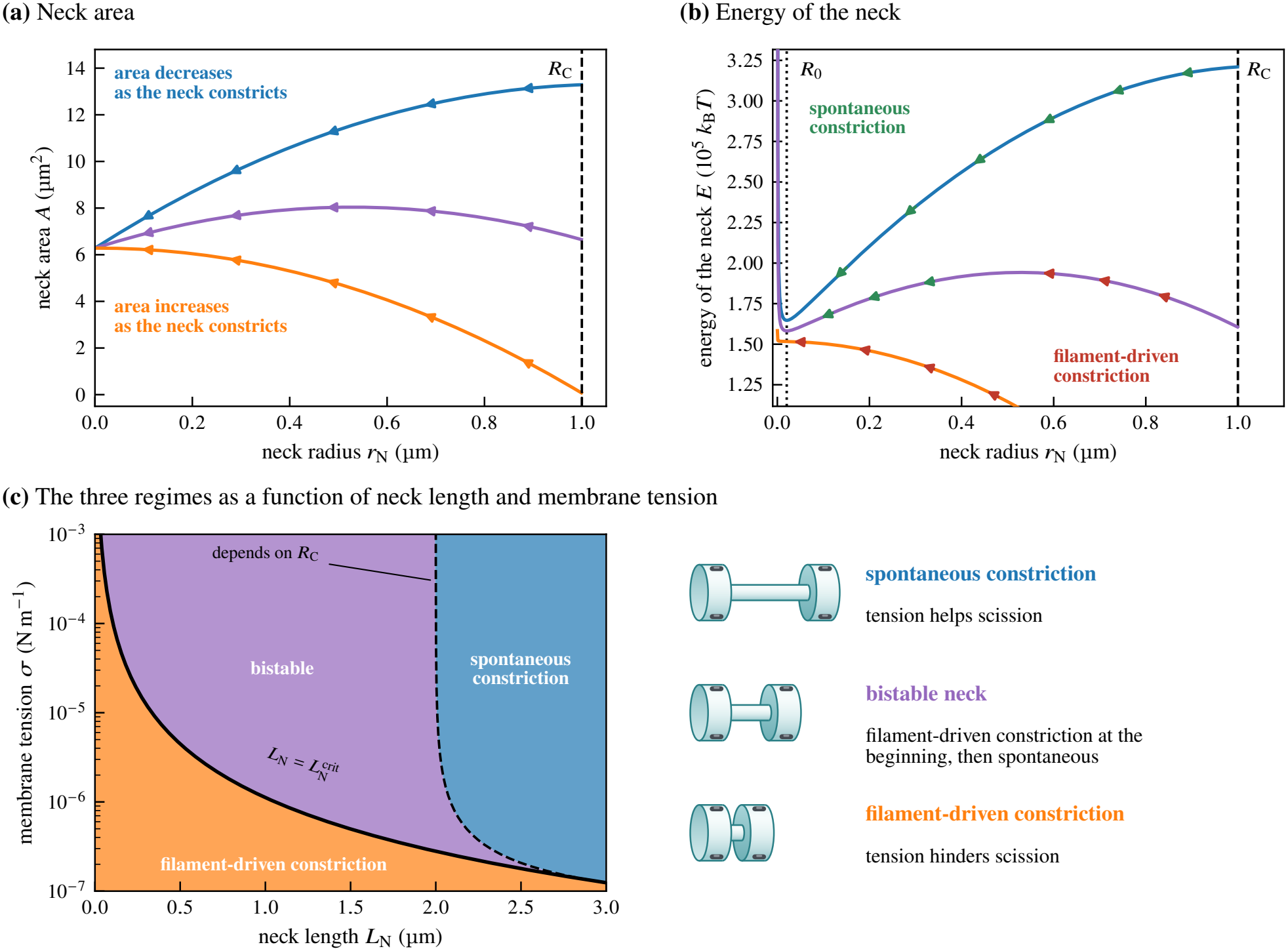
Neck geometry sets the constriction mechanism and the effect of tension. **(a)** Neck area (Eq. 1) as a function of the neck radius. The arrowheads in (a) and (b) point in the direction of constriction (decreasing *r*_N_). Constriction decreases the area of a neck that is longer than its diameter (*L*_N_ > 2*r*_N_) and increases it otherwise. **(b)** Energy of the neck (Eq. 4); the arrowheads are green where constriction lowers the energy and red where it raises the energy, so that a filament is needed. Necks longer than about 2*R*_C_ constrict spontaneously to a minimum close to the free-tube radius *R*_0_, necks shorter than the critical length 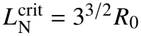 expand back to the cell radius *R*_C_ and must be constricted by a filament, and the necks in between are bistable, with one minimum close to *R*_0_ and another at *R*_C_. **(c)** The regimes as a function of neck length and tension, for *R*_C_ = 1 µm. Solid line: 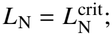 dashed line: boundary between bistable and spontaneously constricting necks, which depends on *R*_C_ (Appendix D). The key on the right shows the three regimes and the colors used in (a)–(c): necks that constrict spontaneously (blue), bistable necks (purple), and necks that must be constricted by a filament (orange). Graphs in (a) and (b) for κ = 20 *k*_B_*T*, *σ* = 1 × 10^−4^ N m^−1^, *R*_C_ = 1 µm and *L*_N_ = 2 µm, 1 µm and 0.01 µm (blue, purple, orange).

The distinction between long and short necks also appears in the neck energy (Eq. 4, Fig. 6b), where it gives three regimes, separated by the critical neck length 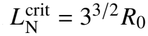 (Appendix D). Necks shorter than *L*_N_^crit^ rest at the cell radius, *r*_N_ = *R*_C_, and if they are brought to a smaller radius by an active force, they expand back as soon as the force is gone (orange line): they can only be cut after filament-driven constriction. Longer necks have a stable minimum close to the radius *R*_0_ of a free tube. If the neck is long compared to the cell radius (*L*_N_ ≳ 2*R*_C_), it constricts spontaneously to this minimum (blue line). Otherwise, the neck is bistable (purple line): it has a second minimum at *r*_N_ = *R*_C_ and needs a push to start constricting, but beyond a tipping point, it constricts spontaneously. Fig. 6c shows the regimes as a function of neck length and tension for *R*_C_ = 1 µm; lowering the tension can turn a neck that constricts spontaneously into a bistable neck and eventually into one that needs a filament. A bistability of a similar kind, controlled by the neck length, has been predicted and observed for lipid tubules held between two rings, which are either close to a wide catenoid or collapsed to a narrow tether (49).

The two mechanisms analyzed above fall into the respective regimes: the necks that constrict spontaneously (Fig. 3) are longer than 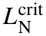, whereas the neck of the filament model (Fig. 5) and the simulated necks are shorter.

Together, these results suggest a simple rule, which we expect to hold as a first approximation. Membrane tension favors a decrease in membrane area. Therefore, it promotes scission when constricting the neck *decreases* the area and hinders scission when constricting the neck *increases* the area. In the first case, tension drives the neck toward a narrow geometry that is easy to cut; in the second case, it pulls the membrane away from the constricting filament.

Bistable necks combine features of the two mechanisms. Depending on where the tipping point lies, they behave more like necks that constrict spontaneously or more like necks that need a filament. Tension can act either way: it makes the constricted neck narrower, which promotes scission, but it also raises the energy needed to reach the tipping point and favors detachment from the filament before the tipping point is reached.

## Discussion

While the naive expectation is that membrane tension promotes the scission of membrane necks, experimental evidence suggests that in many biological systems it is the opposite (10, 11, 15). Using simulations and an analytical model, we showed that both can be true, depending on how the neck is constricted before it is cut. Tension promotes the scission of necks that constrict spontaneously, because it makes the constricted neck narrower. It hinders the scission of necks that must be constricted by a filament, because it makes the membrane detach from the filament. Which of the two applies depends on how constriction changes the area of the neck: membrane tension favors a decrease in membrane area, and constriction decreases the area of necks that are long compared to their width but increases the area of necks that are short compared to their width, in which the annuli connecting the neck to the rest of the cell dominate. Bistable necks lie in between, and the effect of tension on them can go either way. Our model provides a framework for interpreting experiments on the role of membrane tension in neck scission. Many of these experiments concern necks that are constricted from the inside by ESCRT-III filaments. Whether such a neck needs the filament for constriction depends on the tension and on the physical length of the neck: for κ = 20 *k*_B_*T*, the critical neck length 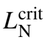 decreases from about 0.3 µm at *σ* = 1 × 10^−5^ N m^−1^ to about 0.1 µm at *σ* = 1 × 10^−4^ N m^−1^ (Fig. 6c). If the neck is shorter than 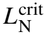, our model predicts that tension hinders its scission, which is consistent with several observations. In dividing human cells, elevated tension in the intercellular bridge delays abscission, and its release triggers the assembly of ESCRT-III and abscission (10); similarly, caveolae promote abscission by buffering the tension in the bridge (15). In endosomes, a reduction of membrane tension increases the recruitment of ESCRT-III and the formation of ILVs (11). In all of these cases, high tension is accompanied by a delayed or reduced recruitment of ESCRT-III (10, 11, 15). Our model suggests an interpretation of this observation: what appears as delayed polymerization could reflect filaments that assemble on the neck and start to constrict it but repeatedly lose the membrane, since at high tension, detachment outcompetes scission at all filament radii (Fig. 5d). In contrast, spontaneous constriction, in which tension promotes scission, may be less prevalent in biological systems. A possible example is the mechanical rupture of intercellular bridges by the traction of the daughter cells as they migrate apart, which has been reported in some cell types when ESCRT-III is absent from the bridge (17, 19). Whether such a rupture resembles spontaneous constriction or the uncontrolled tearing of the membrane at high tension (Fig. 4c) remains to be established.

One important assumption our model makes is that it treats the neck length *L*_N_, the cell radius *R*_C_ and the membrane tension *σ* as constant. However, in many biological processes they change as division proceeds, so that the neck can move from one regime to another (i.e., change its location in Figs. 6c and 8). At any given moment, the neck is in one regime, and our model predicts how tension acts at that moment. The overall effect of tension on division then depends on how long the neck spends in each regime and on when a change in tension is applied. This holds for small changes in tension. Large changes in tension can themselves change the regime of the neck: lowering the tension increases the free-tube radius *R*_0_ and thus the critical neck length, so that a neck that constricts spontaneously can turn into one that needs a filament. Some processes are likely to stay in one regime throughout, like the division of *Sulfolobus acidocaldarius*, where a narrow furrow divides two cells of approximately constant diameter. In other cases, like the scission of the intercellular bridge, the neck geometry is more variable: the neck is created when the microtubules that lead to the midbody are severed, which is facilitated by the recruitment of ESCRT-III and spastin, and, especially when large forces are at play, the resulting deformations could lead to a large variation in both the neck length and the cell radius. The simplest rule of thumb that we would expect biological systems to follow is to either have a neck that constricts spontaneously and increase the tension, or have a neck constricted by a filament and decrease the tension. Both of these would promote scission.

Our model is deliberately minimal and relies on several other assumptions. It assumes an obstruction-free neck, from which the cytoskeleton and other cytoplasmic contents have been removed by biological mechanisms, and it approximates the neck by an idealized cylindrical geometry. It also assumes a constant bending rigidity, which we expect to be the least variable parameter, although membrane composition may change or become inhomogeneous in a dividing cell. Moreover, we compared scission and detachment assuming equal rate prefactors, so that our predictions are valid as trends rather than absolute rates. Finally, our model is agnostic to the source of a change in tension: it applies to intrinsic mechanisms, such as the buffering of membrane tension by caveolae (13, 15), as well as to environmental changes and experimental interventions.

To conclude, our results show that whether membrane tension helps or hinders neck scission depends on how the neck is constricted, which in turn is set by the length of the neck and by how it is connected to the rest of the cell: tension promotes the scission of necks that constrict spontaneously and hinders the scission of necks that must be constricted by a filament. This resolves the apparent contradiction between the naive expectation that tension promotes scission and the mounting experimental evidence that in many biological systems elevated membrane tension delays or inhibits the scission of a membrane neck. Since the quantities included in our model, like the neck geometry and membrane tension, can be probed experimentally, the model provides a simple and testable framework for interpreting experiments on membrane neck scission.

## Appendix A: Details of the simulations

All numerical values in this appendix are given in simulation units.

The simulation was set up with 70 000 YLZ particles arranged in a hexagonal lattice on a cylindrical surface with a circumference of 330 particles (i.e., a radius of ≈ 52 *σ*_0_, where *σ*_0_ is the diameter of a YLZ particle, the unit of length). The parameters of the YLZ potential (42) were: ε = 4.34, *μ*_YLZ_ = 3.0, ζ = 4, 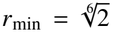, *r*_c_ = 2.6, *θ*_0_ = 0. Periodic boundary conditions were used; along its axis (*z*), the tube was connected to its own periodic image, and in the other two directions the box was wide enough that the tube did not interact with its images.

The filament consisted of 480 triplet subunits and was initialized as a helix adhered to the inside of the cylinder. The triplets were rigid bodies, and neighboring triplets were connected by 9 harmonic bonds of strength 600, with lengths corresponding to the helical geometry at the given radius of curvature.

Membrane and filament particles interact in a volume-excluding way via a Lennard-Jones (LJ) potential (`lj/cut`) with parameters: ε_LJ_ = 2, *σ*_LJ_ = 1, 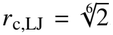. In addition, adhesive filament particles attract the membrane particles via an LJ potential (`lj/cut`) with parameters: 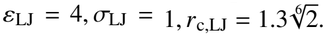.

The simulation was carried out with a timestep of 0.01 units of time. The integration was done first using fix nve/asphere (velocity-Verlet time integration) and fix `langevin` (a Langevin thermostat) for the NVT ensemble for 10 units of time with parameters *T* = 1, *T*_damp_ = 1, followed by an equilibration under `fix nph` (a Nosé–Hoover barostat) for the NPT ensemble for 1000 units of time with parameter *P*_damp_ = 1000 and pressure corresponding to the desired tension.

The way we controlled membrane tension with a barostat was introduced previously (43), and we refer the reader there for more details. In summary, we define a volume-less pressure tensor *P*^′^ that can be used by the barostat and that is easily relatable to the membrane tension. This quantity is defined as

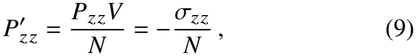

where *V* = *L*_*x*_ *L*_*y*_ *L*_*z*_ is the box volume and *N* is the number of membrane particles and *σ*_*zz*_ is the *zz* stress tensor component. This is the negative of the average stress per YLZ particle. We can relate *P*^′^ to membrane tension *σ* as

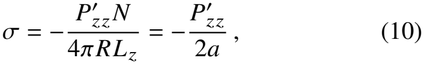

where we used the area of the membrane cylinder of radius *R* and length *L*_*z*_, *A* = *N a* = 2*πRL*_*z*_, with *a* being the membrane area per YLZ particle, which was shown to be almost constant and equal to ≈ 0.86 (simulation units)^2^.

The filament was constricted to a radius of curvature of ≈2.7 (i.e., a circumference of 17 subunits) by changing the bond lengths of one randomly chosen pair of neighboring triplets every 5 units of time, until all bonds corresponded to the new radius.

The disassembly of the filament was done by deleting the bonds holding the terminal triplets every 20 units of time. At the same time, the adhesive interaction of the freed triplets with the membrane was removed.

After the disassembly, the simulation was run for a further 300 units of time.

## Appendix B: Geometry of the detachment model

In the detachment model (Fig. 7), the cross-section of the tube consists of two partially overlapping circles of radii *r*_F_ (the filament) and *r*_N_ (the free membrane part of the tube), where *θ* is the half-angle of membrane wrapping of the filament and *φ* is the half-angle subtended by the common chord at the center of the *r*_N_ circle. For given radii, the wrapping angle *θ* determines *φ* as

**Figure 7:**
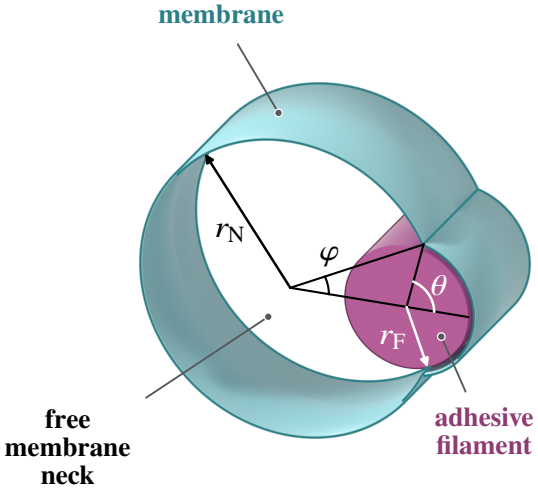
Geometry of the detachment model. Cross-section of the tube while the membrane detaches from the filament, at a fixed filament radius *r*_F_. The membrane wraps the adhesive filament over the half-angle *θ*; the free part of the membrane is an arc of radius *r*_N_, and *φ* is the half-angle of the common chord seen from the center of this arc.

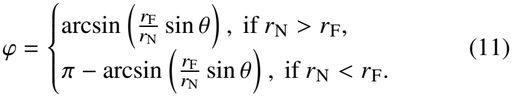

In the case *r*_N_ < *r*_F_, the same angle *θ*, which only defines the common chord, is also compatible with a second value of *φ*, for which the free-membrane circle overlaps less with the filament circle. We exclude this geometry, because it is unlikely to be the outcome of a thermal fluctuation: it results in sharper kinks in the membrane. The area of the intersection of the two circles, which determines the cross-sectional area of the tube and thus the area of the annuli, is

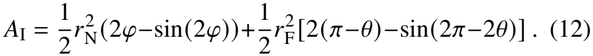

## Appendix C: Detachment model, and rates of scission and detachment

*Energy of the neck*. The membrane surface of the tube consists of the part wrapped around the filament, which gains adhesion energy, and the free part, and their areas are

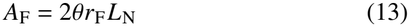

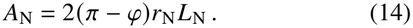

The cross-sectional area of the tube, 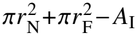, determines the area of the annuli (Appendix B). The energy of the neck has three contributions: the tension energy of the total membrane area (annuli and tube surface), the adhesion energy of the wrapped part, and the bending energy of the two cylindrical parts of the tube surface. In units of κ and written out in terms of the geometry, Eq. 7 reads

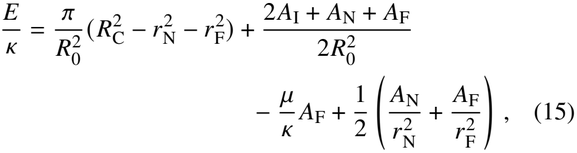

where *μ* is the adhesion energy per area of membrane adhered to the filament; we use *μ* = 0.01 mJ m^−2^ in all calculations.

### Detachment pathway

Now that we have a description of the possible geometries and their energies, we wish to find a reaction pathway that is followed going from a fully wrapped filament to an expanded neck. We assume that the limiting factor of this reaction is the membrane area present in the tube + annuli. For a neck that rests at the cell radius, the fully wrapped filament is the maximum area configuration. Should the neck expand, area gets released and pulled into the rest of the cell by membrane tension. Therefore, we choose the area of the neck (including the annuli) as the reaction coordinate that we follow over the course of detachment.

We start with the fully wrapped filament and then gradually decrease the area in steps and for each value of the area we find the minimum possible energy by varying *r*_N_ and *θ*. An example of a resulting energy profile is shown in Fig. 5b. We repeat this for different values of filament radius *r*_F_ and membrane tension *σ*.

### Energy barriers

The resulting barriers are shown in Fig. 5c. We find that the energy barrier for detachment always decreases with tension. This is in line with the intuition of tension “pulling the membrane away” from the neck region (which here leads to neck expansion, i.e., detachment). For low tensions (blue solid line) we find that the activation energy increases approximately linearly with the filament radius, which is in line with the intuitive expectation based on the linearly increasing contact area between the filament and the membrane. At high tension (red solid line), in contrast, there is no barrier to detachment at all: the fully wrapped neck is unstable and expands immediately. An interesting case occurs for medium tensions (orange solid line), where the activation barrier decreases with increasing filament radius. This feature, however, is not important for our conclusions.

We can compare detachment activation energies to the scission activation energies, which can be calculated using Eq. 6 with the radius given by the filament radius *r*_F_. As one may intuitively expect, scission energies increase with both tension and filament radius (Fig. 5c). In addition, we see that for low tensions (blue dashed line), scission energies are much smaller than detachment energies regardless of the filament radius. On the other hand, for high tensions, the scission energies are much higher (not shown) than detachment energies for all values of the filament radius. For medium tensions (orange dashed line), we also get lower energies for detachment compared to scission.

### Probabilities of scission and detachment

Filament-driven constriction involves two very different time scales. The filament shrinks slowly: in biological systems, constriction takes minutes to tens of minutes (20, 35). Scission and detachment, in contrast, are rare stochastic events, but once they occur, they happen almost instantaneously. We can therefore consider the system at a fixed filament radius *r*_F_ over a short time interval *Δt*. Within this interval, the most likely outcome is that the filament continues to shrink. If an event does occur, however, it is either scission or detachment, and the ratio of their probabilities is given by Eq. 8. Fig. 5d shows how the ratio of these probabilities changes for different tensions *σ* and filament radii *r*_F_, assuming 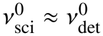.

### Rates

Two further points determine how the ratio of probabilities in Fig. 5d translates into the outcome of a division. First, even if scission is more likely than detachment at small filament radii, the neck reaches small radii only if the membrane has not detached at larger radii. Second, even if scission is far more likely than detachment at all filament radii, its rate can be negligible even on macroscopic time scales, so the filament has to constrict the neck before scission can occur.

All the activation energy barriers predicted by our models are very high compared to those of molecular reactions, in line with the fact that the “reaction” needs to occur exactly once on a macroscopic time scale. However, the predicted rates vary over tens of orders of magnitude with both radius and tension, so that even on macroscopic time scales an event may practically never happen. Thus, we expect that at large filament radii, neither of the two events happens and the filament slowly constricts the neck, and only at smaller radii does either scission or detachment occur.

## Appendix D: Neck area and the regimes

### Neck area

For very long necks, the connection to the rest of the cell becomes negligible and so the neck area decreases with decreasing neck radius with a clear minimum at *r*_N_ = 0. In contrast, for very short necks, the two annuli that connect the neck to the rest of the cell dominate, and the neck area decreases with increasing neck radius for all but very small radii (*r*_N_ < *L*_N_ /2). This results in a global area minimum at *r*_N_ = *R*_C_ and only a shallow local minimum at *r*_N_ = 0. The two minima, at *r*_N_ = 0 and at *r*_N_ = *R*_C_, have equal area for *L*_N_ = *R*_C_. (Note that these two area-based cases do not exactly correspond to the energy-based regimes of Fig. 6.) An important property of our model behind many of our predictions is that it reproduces a neck shape with a minimum area at a specific, finite, nonzero radius for short necks. This property is shared with the exact minimum-area surface connecting the ends of the neck, which is known to be the shape of a catenoid. A real membrane cannot adopt the catenoid exactly, because its bending rigidity does not allow the sharp bend where the catenoid meets the rest of the cell, but it also has an equilibrium at a finite radius. Given this, our neck model can capture the influence of membrane tension on the neck shape even though it simplifies the geometry.

### Critical neck length

At 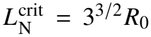, the energy as a function of *r*_N_ changes from having a minimum and a maximum to having just an inflection point, as can be derived from examining its first and second derivatives. For necks shorter than 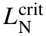, the energy minimum is exactly at the cell radius *r*_N_ = *R*_C_ for most values of membrane tension, but for very small values (*σ* < 1 × 10^−8^ N m^−1^ for κ = 20*k*_B_*T*), the energy minimum slowly moves to radii larger than the cell radius (“bulging”).

### Dependence on the cell radius

While the boundary at 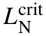 is determined solely by *L*_N_, *σ* and κ, whether a longer neck constricts spontaneously or is bistable is controlled by the cell radius *R*_C_. For *R*_C_ = 1 µm (Fig. 6c), longer necks constrict spontaneously if *L*_N_ ≳ 2*R*_C_ and are bistable otherwise (dashed line), with this boundary moving to longer necks at low tension.

Fig. 8 shows the regimes as a function of neck length and cell radius at four tensions: a neck longer than 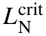 constricts spontaneously if the cell radius is small (*R*_C_ ≲ *L*_N_ /2) and is bistable if it is large, and at *σ* = 1 × 10^−7^ N m^−1^ all necks shown need a filament.

**Figure 8:**
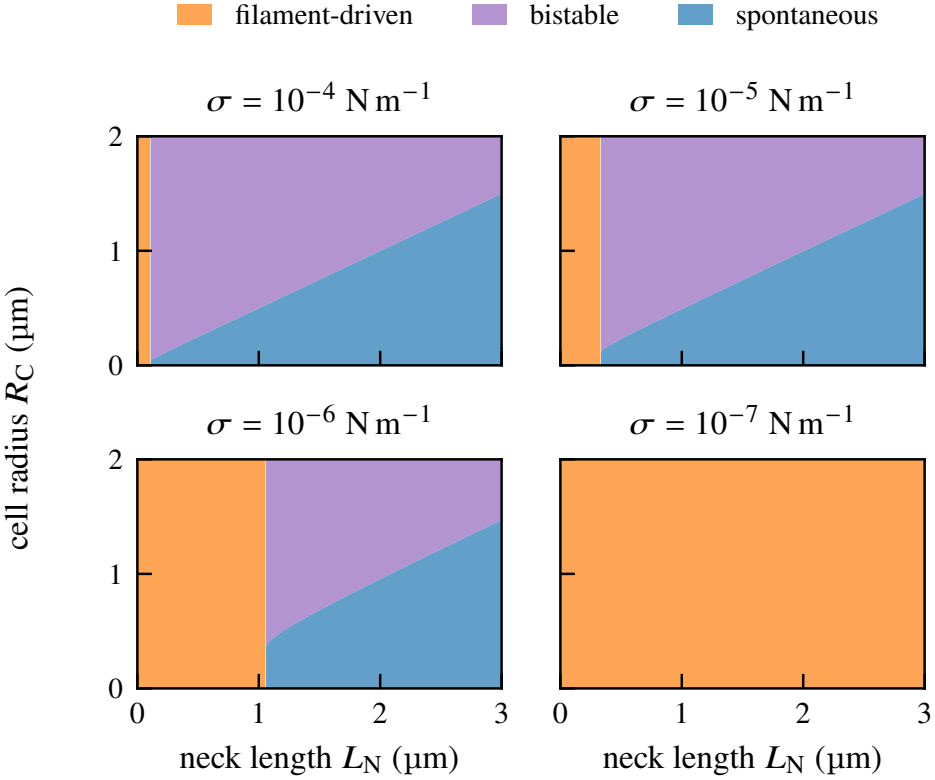
The regimes as a function of neck length and cell radius. Each panel shows one membrane tension, given above the panel, for κ = 20 *k*_B_*T*. Colors as in Fig. 6.

## Data and code availability

The data and code supporting this study will be made publicly available upon publication.

## Author contributions

F.F. and A.P. developed the analytical model. A.P. developed and carried out numerical simulations and analytical computations, including all visualizations. A.Š. supervised the project. All authors discussed the research throughout and wrote the manuscript.

## Declaration of generative AI and AI-assisted technologies in the manuscript preparation process

The authors wrote the complete first draft of the manuscript themselves. Afterwards, they used Claude (Anthropic) to revise the text and to assist with the scripts that draw the figures. The authors reviewed all of these changes and take full responsibility for the content of the published article.

## Acknowledgments

We thank Pierre Sens for helpful discussions at an early stage of this work and Yongick Cho for a critical reading of the manuscript. A.P. acknowledges funding by the European Union’s Horizon 2020 research and innovation program under Marie Skłodowska-Curie Grant Agreement No. 101034413. F.F. acknowledges financial support by the NOMIS Foundation. A.Š. acknowledges funding by ERC Starting Grant “NEPA” 802960 and the Volkswagen Foundation Grant Az 96727. A.Š. acknowledges the ComeInCell network (funded by the European Union’s Horizon Europe research and innovation program under the Marie Skłodowska-Curie grant agreement No. 101168939), which provided a favorable interaction environment.

